# A function-dependent mutational atlas of EBV genomic variants associated with disease diversity

**DOI:** 10.64898/2026.12.09.772480

**Authors:** Jianxin Wang, Xinghuan Ding, Li Huang, Xiaorui Liu, Jiyin Wang, Minghang Yu, Chaoyang Xiong, Jun Zhang, Xi Wang

**Author notes:** These authors contributed equally: Jianxin Wang, Xinghuan Ding, Li Huang.

## Abstract

Epstein–Barr virus (EBV) infects more than 90% of adults worldwide and is associated with diverse cancers, lymphomas and chronic infections. How viral genome variation relates to these different diseases remains unclear. Here, we show that EBV genomic variants are systematically associated with disease outcome through function-dependent mutational patterns. Analyzing 1140 EBV whole genomes spanning ten diseases and healthy carriers, we found that variation distributes by gene function. Immune-evasion genes vary mostly through regulatory sequence, whereas latent-maintenance and structural genes vary through coding changes. A classifier built on 2436 genomic features distinguished disease identity above chance under five-fold cross-validation (macro F1 0.574). Model attribution prioritized 211 representative candidate disease-discriminating positions enriched in non-coding regions (31% versus 23%; *P* = 0.009). These positions mapped to three functional axes (immune evasion, latency signaling and lytic activity), which we use as an interpretative framework. Functional assays showed that selected BCRF1 and LMP-1 variants alter reporter gene expression or signaling, and a BHLF1 variant affects EBV DNA levels in culture supernatant. Together, these results provide a functional atlas of disease-associated EBV variation and candidate mechanisms by which viral sequence variation may contribute to disease heterogeneity.

---

Epstein-Barr virus (EBV) infects more than 90% of the global adult population and establishes lifelong latency^1^. Yet the diseases it causes are highly diverse, ranging from self-limiting infectious mononucleosis to nasopharyngeal and gastric carcinomas, multiple B-cell and T/NK-cell lymphomas, and chronic active EBV infection (CAEBV) ^2–5^. These diseases account for an estimated 265000 new cancer cases each year^6–9^. How a single, evolutionarily conserved virus generates such diverse phenotypes is a central unresolved question in EBV biology.

This heterogeneity is shaped by viral, host and environmental factors. Host determinants, particularly HLA polymorphisms and immune surveillance capacity, influence disease susceptibility^10–12^. Environmental co-factors such as dietary carcinogens, malaria co-infection and immunosuppression are recognized risk modifiers^6,7^. Yet these factors cannot fully explain which disease an individual develops. People with similar host genetics in the same endemic region can develop different EBV-associated diseases. Moreover, the non-random association between specific viral strains and particular pathological types cannot be explained by geography or host ancestry alone^13–15^. These clues suggest that viral genomic variation may be a key contributor to distinct disease phenotypes. The prevailing paradigm has attributed EBV disease diversity to latent gene expression programs (Latency 0–III)^16^, stereotypically linked to specific diseases^6,13,17,18^. This model, however, does not fully account for how sequence variation within viral genes channels infection toward distinct outcomes. Two observations suggest that latency-program assignment alone is insufficient. First, CAEBV is defined by aberrant sustained lytic activity, not an altered latency program, suggesting that the lytic cycle may constitute an additional pathogenic axis. Second, healthy carriers and Burkitt lymphoma both exhibit Latency I yet occupy opposite ends of the clinical spectrum. Four decades of candidate-gene studies and whole-genome sequencing have expanded the EBV variant catalog^13,19–27^. These studies, however, address individual genes or variants, and the field has lacked an integrative framework linking genome-wide variation to disease. Building such a framework requires population-scale genomes spanning multiple diseases, unbiased computational methods to identify combinatorial features, and functional validation of candidate loci.

Here, we show that EBV genomic variation is systematically associated with disease outcome through function-dependent mutational patterns. By analyzing 1140 EBV whole genomes spanning ten diseases, healthy carriers and nine geographic regions, we build a three-part argument. First, variation distributes by gene function. Second, this variation distinguishes disease identity after controlling for geography. Third, representative prioritized variants alter gene function. Together, these lines of evidence provide a functional atlas of disease-associated EBV variation and candidate mechanisms by which viral sequence variation may contribute to disease heterogeneity.

## Results

### EBV cohort and genomic variation landscape

We downloaded 1377 EBV isolate genomes from the DDBJ and NCBI Sequence Read Archives and subjected them to systematic quality control (**Extended Data Fig. 1**). After filtering for at least 78% genome coverage and 100× mean sequencing depth, 1176 samples passed quality control (**Fig. 1A**). After excluding infectious mononucleosis (n = 8) and hemophagocytic lymphohistiocytosis (n = 4) as separate categories because of small sample size, 1164 samples spanning ten diseases, healthy carriers and an unclassified Other group were retained, yielding 8232 variant positions. The cohort was dominated by nasopharyngeal carcinoma (NPC, n=417) and healthy carriers (n=201), followed by gastric carcinoma (GC, n=162), CAEBV (n=108) and Burkitt lymphoma (BL, n=80). Rarer entities included extranodal NK/T-cell lymphoma, Hodgkin lymphoma (HL), diffuse large B-cell lymphoma (DLBCL), post-transplant lymphoproliferative disorder (PTLD) and several T-cell lymphomas (**Fig. 1B**). This imbalance reflects the composition of publicly available EBV genomes and was addressed by stratified cross-validation. Samples originated from nine geographic regions, predominantly East Asia (**Fig. 1C**). Of 171823 positions analyzed, 22806 (13.3%) carried at least one variant. Substitutions were dominated by C>T transitions consistent with APOBEC-mediated mutagenesis. Sliding-window analysis identified 29 significant mutation hotspots (**Extended Data Fig. 2A**). The most prominent hotspot spanned the LMP-1/BALF1 locus (fold change 7.9), followed by the BCRF1/vIL-10 region and the EBNA-3 family locus (**Fig. 1D**). Per-gene variant-enrichment analysis identified LMP-1 and EBNA-1 as the most significantly enriched genes (**Fig. 1E**). Linkage-disequilibrium analysis of 2656 common positions detected a long-range signal between the EBNA-2/LP and EBNA-3 loci (*r* = 0.911). This robustly classified samples into EBV type 1 (92.7%) and type 2 (7.3%) (**Fig. 1F**). The recovery of the classical type 1/type 2 structure, established in the 1980s^22,23^, confirms that our pipeline reproduces known EBV biology.

**Figure 1.**
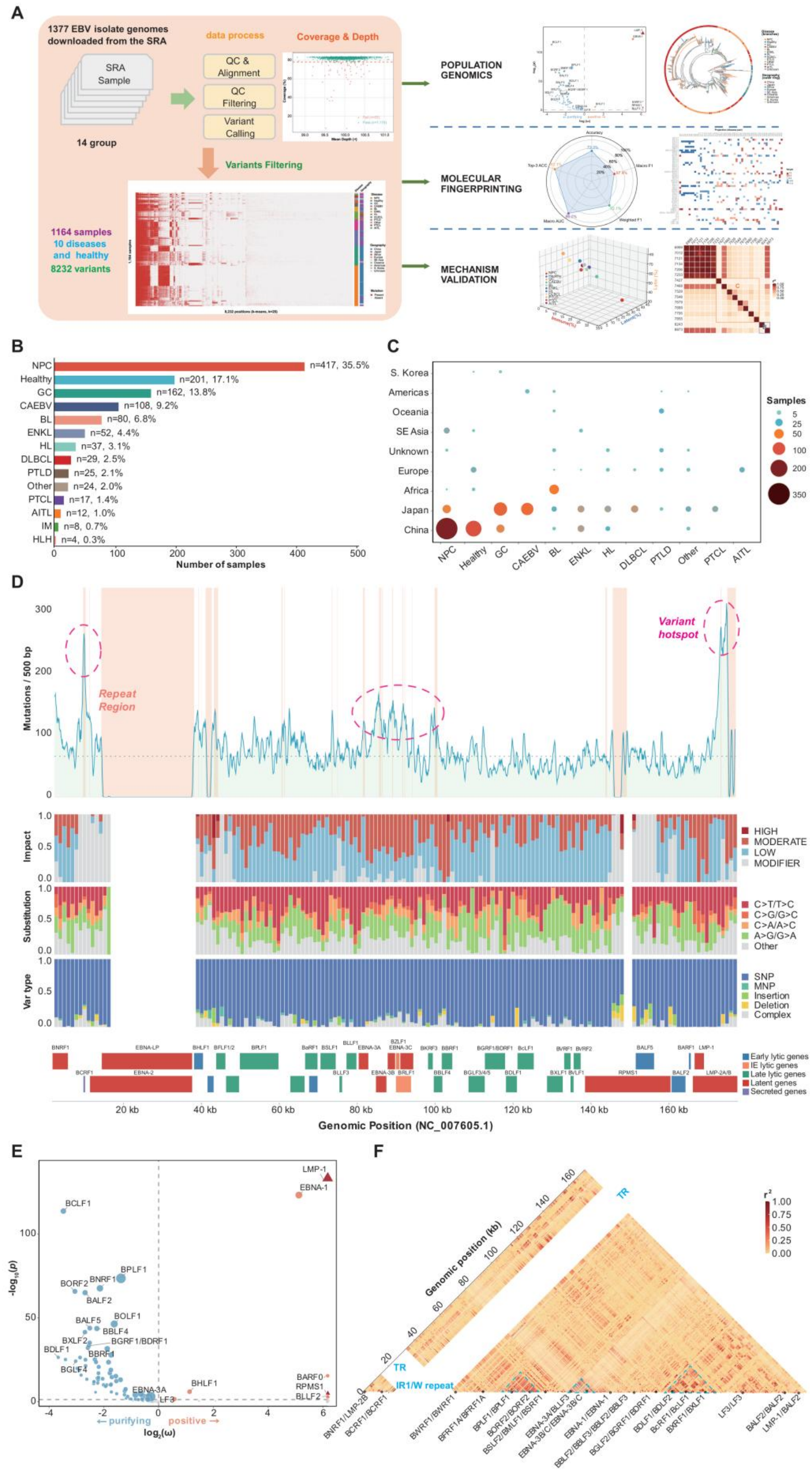
EBV cohort and genomic variation landscape. A, Data-processing and analysis pipeline: 1377 EBV isolate genomes downloaded from public SRA archives were subjected to QC (≥78% genome coverage, ≥100× mean depth), read alignment to the EBV reference NC_007605.1 and variant calling, yielding 1176 QC-passing samples, of which 1164 were retained spanning ten EBV-associated diseases, healthy carriers and an unclassified Other group with 8232 variant positions feeding the downstream population-genomics, molecular-fingerprinting and mechanism-validation modules. B, Sample size per disease category (NPC, n = 417; Healthy, n = 201; GC, n = 162; CAEBV, n = 108; BL, n = 80; ENKL, n = 52; HL, n = 37; DLBCL, n = 29; PTLD, n = 25; Other, n = 24; PTCL, n = 17; AITL, n = 12; IM, n = 8; HLH, n = 4). C, Disease × geography composition across nine geographic regions (S. Korea, Americas, Oceania, SE Asia, Unknown, Europe, Africa, Japan, China), with circle area proportional to sample count. D, Variant-level distributions along the EBV reference genome: mutation density per 500-bp window with the repeat region and representative variant hotspots highlighted, functional-impact composition (HIGH/MODERATE/LOW/MODIFIER), six-class substitution spectrum (C>T/T>C dominant) and variant class (SNP/MNP/insertion/deletion/complex), overlaid on the annotated EBV gene map (early-lytic, late-lytic, latent and secreted gene tracks). E, Per-gene variant-enrichment volcano plot (log2(a/b) versus −log10(p)), highlighting LMP-1 and EBNA-1 as the most significantly enriched genes. F, Pairwise *r²* linkage-disequilibrium matrix detecting the long-range LD block spanning EBNA-2, EBNA-LP and the EBNA-3 family (EBNA-3A/3B/3C) that defines EBV type 1/type 2 structure.

### Variation distribution reflects gene function

Variant annotation revealed that 76.3% of variants fell within coding regions. High-impact variants (frameshift, nonsense, splice-site disruption) constituted only 1.2%, indicating strong protein-level constraint (**Fig. 2A**). Genome-wide dN/dS analysis revealed EBV as highly conserved. Of 84 protein-coding genes, 67 showed purifying selection (ω <1), and only a few showed positive selection, most prominently BHLF1 (ω=2.2) (**Fig. 2B**). EBNA-1 had an implausibly high ω (34.8) that reflects its low-complexity Gly-Ala repeat, not genuine positive selection^28^. The EBNA-1 estimate should be interpreted cautiously, because its repeat region is prone to alignment artefacts^29^. At the gene level, the ratio of regulatory to coding variation correlated with protein function. The immune-evasion gene BCRF1 (vIL-10) showed 100% of mutations in regulatory regions. By contrast, the latent nuclear antigen EBNA-1 showed 88% missense variants with essentially no regulatory mutations (**Fig. 2C**, Fisher’s exact test, *P* <10⁻⁵⁰). This dichotomy extended across the lytic cascade, immediate-early genes showed 48% regulatory variation, late lytic genes 22%, and early lytic genes 16% (**Fig. 2F**, *P* <0.001). Hierarchical clustering of 87 EBV genes identified four evolutionary strategy classes: regulatory-dominant (Cluster 1, n=15), synonymous-rich (Cluster 2, n=23), mixed (Cluster 3, n=41) and missense-dominant (n=14) (**Fig. 2E**). Regulatory-dominant genes were enriched for immune-modulation and immediate-early-switch functions, whereas missense-dominant genes were enriched for latent-maintenance and structural functions (**Fig. 2G**). Regulatory-dominant genes also showed higher regulatory-to-coding ratios (Mann-Whitney U test, *P* <0.001). These observations suggest a tendency, not a general principle. Genes whose fitness depends on expression timing tend to vary through regulatory sequence, whereas genes whose fitness depends on amino-acid sequence tend to vary through coding changes. This genome-wide tendency may explain the non-coding enrichment of disease-discriminating positions, as examined below.

**Figure 2.**
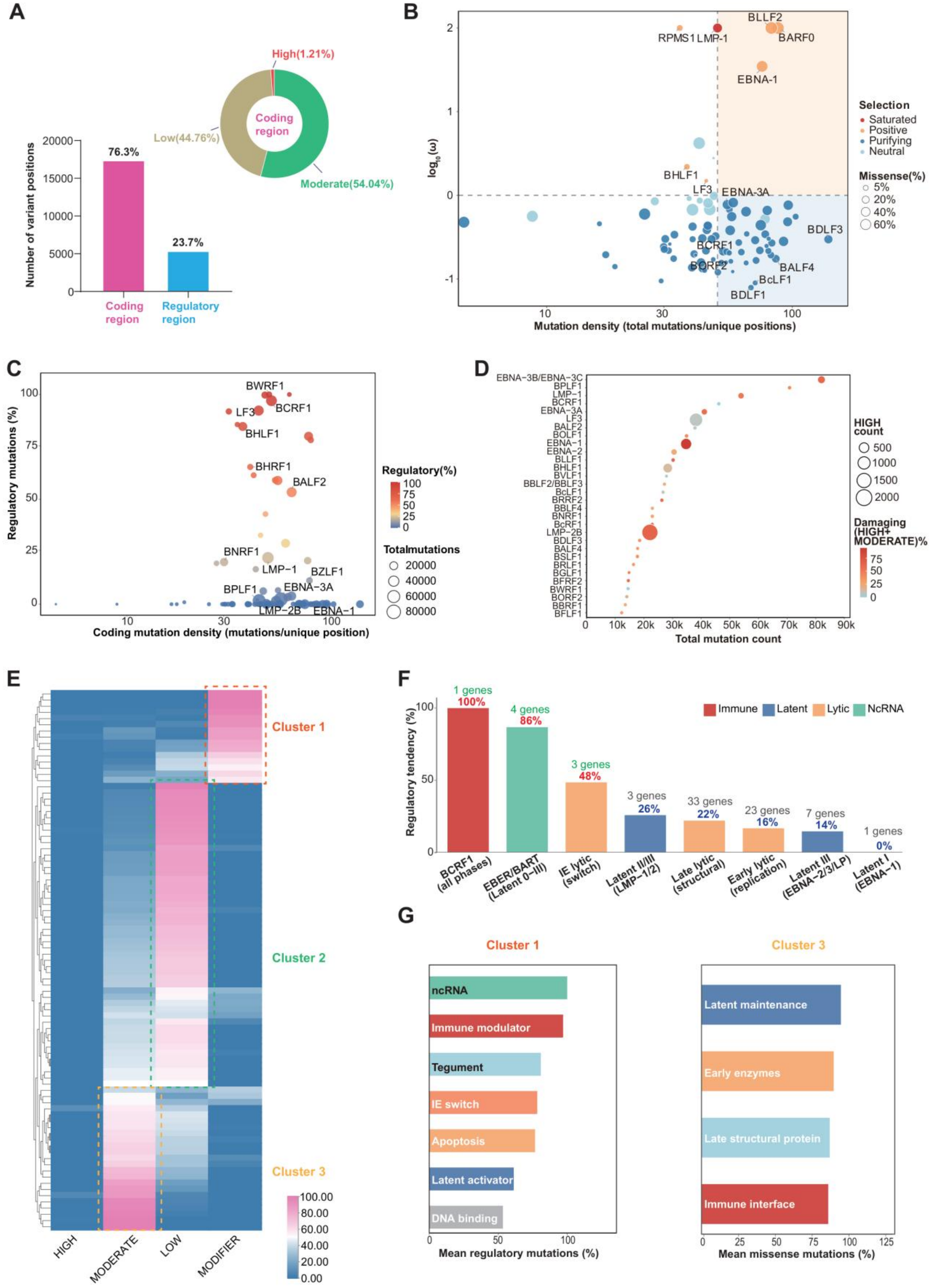
Variation distribution reflects gene function. **A**, Coding versus regulatory variant proportions (76.3% versus 23.7%) and functional-impact distribution (MODERATE 54.0%, LOW 44.8%, HIGH 1.2%). **B**, Mutation density versus log10(dN/dS, ω) across EBV protein-coding genes, colored by selection category (saturated, positive, purifying, neutral) and sized by missense%; the clearest positive-selection signal is BHLF1 (ω = 2.2); the implausibly high ω for EBNA-1 (34.8) reflects its Gly-Ala repeat rather than genuine positive selection. **C–E**, Impact distributions across variant classes: **C**, regulatory mutation proportion versus coding mutation density by gene; **D**, HIGH and damaging (HIGH+MODERATE) variant counts versus total mutation count by gene; **E**, gene clustering (Clusters 1–3) by impact profile across HIGH/MODERATE/LOW/MODIFIER. **F**, Regulatory tendency by gene class (BCRF1, 100%; EBER/BART, 86%; immediate-early lytic, 48%; latent II/III, 26%; late lytic, 22%; early lytic, 16%; latent III, 14%; latent I, 0%). **G**, Cluster-resolved distributions of mean regulatory and mean missense mutations across gene categories, with Cluster 1 (regulatory-dominant) enriched for ncRNA, immune-modulator, tegument, immediate-early-switch, apoptosis, latent-activator and DNA-binding functions and Cluster 3 (missense-dominant) enriched for latent-maintenance, early-enzyme, late-structural-protein and immune-interface functions, identifying four evolutionary strategy classes (regulatory-dominant, missense-dominant, synonymous-rich, mixed).

### Disease-specific EBV variation is genuine and partly independent of geography

Because EBV variation correlates with geography, we verified that the disease-associated signal is not a geographic artefact. Disease explains a modest 5.9% of genomic variance, and 85% of samples are East Asian. Unsupervised clustering of 1164 samples on 8232 positions showed that samples cluster primarily by geography (k=25, **Fig. 3A**). Variance partitioning confirmed this: geography accounted for 13.0% of genomic variance (*P* <0.001), whereas disease independently explained 5.9% after adjustment (*P* <0.001), with 81.1% residual (**Fig. 3B**). Three layers of evidence supported the authenticity of the disease signal. First, 89.4% of 66 pairwise disease comparisons were significant, with angioimmunoblastic T-cell lymphoma showing the most distinctive EBV profile (**Fig. 3C, D, E**). Second, within-Japan PERMANOVA retained 15 of 36 significant differences. Third, geographic inflation of pairwise R² averaged only 0.7 percentage points (**Fig. 3F**). Phylogenetic analysis confirmed that disease categories do not form monophyletic clades; tree topology primarily reflects geography, with disease signals as local shifts (**Fig. 3G**). Classical genotyping showed that EBV type 2 is enriched in B-cell lymphomas (BL 22%, DLBCL 21%) relative to epithelial malignancy (NPC 3.8%) and chronic infection (CAEBV 1.9%) (**Fig. 3H, I**; Fisher’s exact test, *P* <0.001 for BL versus NPC). This distribution also partly reflects geography: type 2 is most frequent in Africa (30%) and rare in East Asia (**Fig. 3J**).

**Figure 3.**
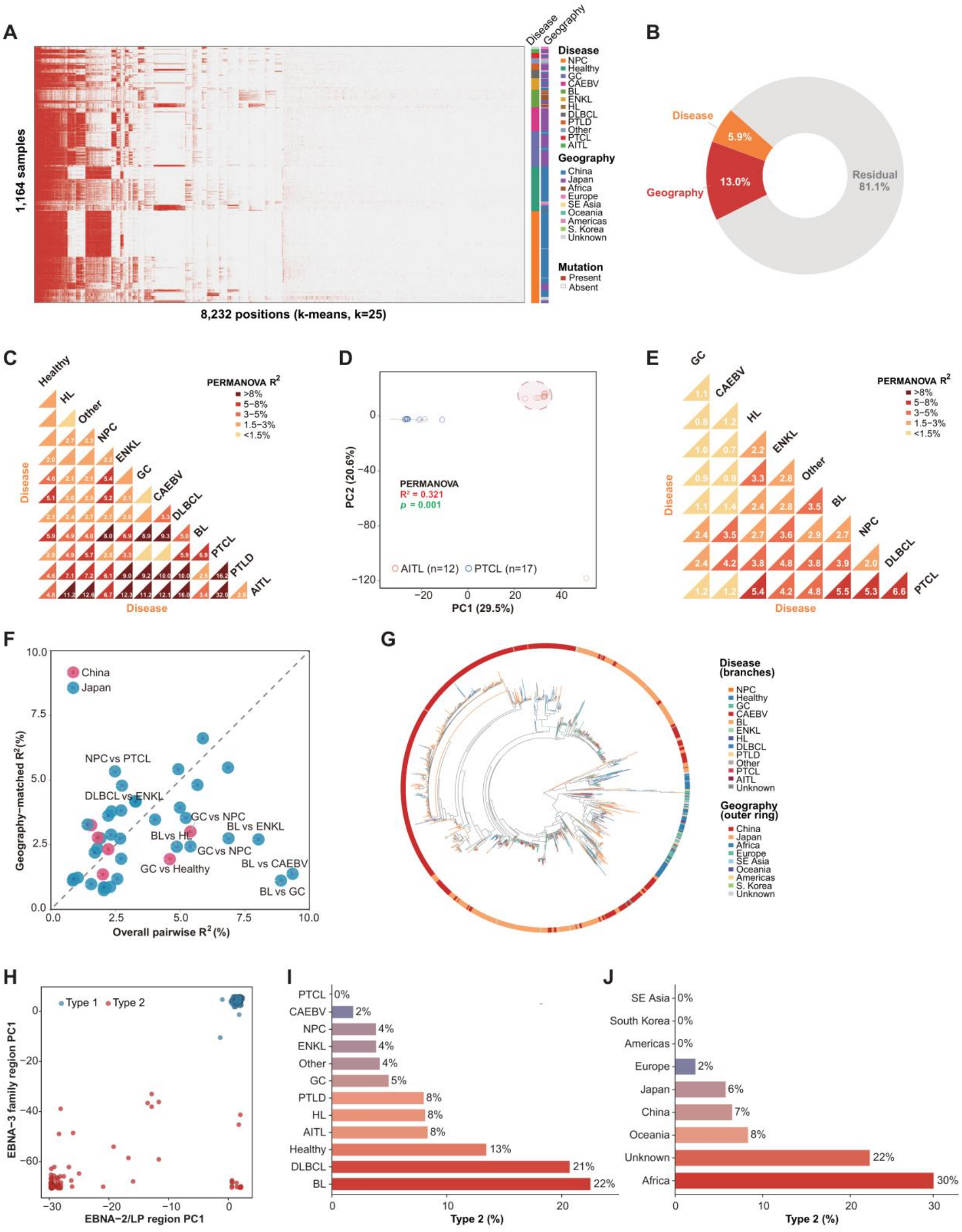
Disease-specific EBV variation is genuine and partly independent of geography. **A**, K-means clustering (k = 25) of 1164 samples on 8232 positions, colored by disease and geography, showing clustering primarily by geography. **B**, Variance partitioning: disease 5.9% (geography-adjusted), geography 13.0%, residual 81.1%. **C**, Pairwise PERMANOVA R² matrix across all 12 disease categories (66 comparisons; 89.4% significant, median R² = 0.043), colored by R² bins. **D**, PCA of AITL (n = 12) versus PTCL (n = 17) on EBV variant profiles (PERMANOVA R² = 0.321, *P* = 0.001). **E**, Pairwise PERMANOVA R² matrix for the eight-disease subset, highlighting that the highest pairwise R² values occur between B-cell lymphomas (BL–DLBCL 9.3%, BL–HL 6.9%, BL–ENKL 5.7%). **F**, Overall pairwise R² versus geography-matched R² across disease comparisons (median inflation ≈0.7 percentage points). **G**, Maximum-likelihood phylogeny of all 1,164 samples, colored by disease on inner branches and by geography on the outer ring; no disease-specific monophyletic clades are observed. **H**, EBNA-2/LP region PC1 versus EBNA-3 family region PC1, color-coded by EBV type 1/type 2. **I**, Type 2 EBV frequency by disease, showing disease-specific distribution (highest in BL, 22%, and DLBCL, 21%; lowest in NPC, 3.8% and CAEBV, 1.9%), consistent with the viral genotype correlating with disease type. **J**, Type 2 EBV frequency by geography (highest in Africa, 30%, and Unknown, 22%), showing that the type 2 distribution also reflects geography.

### A classifier prioritizes 211 representative disease-discriminating positions

We trained an XGBoost multi-class classifier on 1140 samples across 11 classes using 2,436 engineered features (881 individual positions, 1500 pairwise interactions, 55 disease-pair projections; **Fig. 4A**). Tree-based models (XGBoost and histogram gradient boosting) substantially outperformed linear models (**Extended Data Fig. 3**). Under five-fold stratified cross-validation, the optimized model achieved a macro F1 of 0.574 (6.4-fold above chance), a macro AUC of 0.960, and a weighted F1 of 0.721 (**Fig. 4B**). This macro F1 was attributable mainly to well-separated classes (NPC, BL), whereas rarer lymphoid malignancies were poorly discriminated. NPC (F1=0.83) and BL (F1=0.80) were highly discriminable. By contrast, DLBCL (F1=0.18), HL (F1=0.33) and ENKL (F1=0.35) overlapped extensively with related lymphoid malignancies (**Fig. 4C, D**). Top-k analysis showed overall accuracy rising from 73.3% (Top-1) to 91.1% (Top-3). The most difficult diseases benefited most: the HL hit rate rose from 27.0% to 51.4%, and DLBCL from 6.9% to 44.8% (**Fig. 4E**). Decision-curve analysis showed net benefit across clinical thresholds for most diseases (**Extended Data Fig. 4**). Decomposition of SHAP importance showed that composite features dominated (projection 57.3%, individual variants 33.7%, interactions 8.9%), indicating that disease identity is encoded combinatorially (**Fig. 4F**). The 55 projection features alone achieved a macro F1 of 0.554, matching all 881 individual positions (0.549) with only 6% of the features. Projection features are, however, less readily interpretable, limiting their biological interpretability. The 211 representative candidate disease-discriminating positions, prioritized by model attribution (**Fig. 4G**), showed disease-specific SHAP patterns (**Fig. 4H**) and functional-category enrichment **(Fig. 4I**). Regulatory variants were enriched relative to their genome-wide frequency (31% versus 23%; *P* =0.009; OR=1.50) and contributed 38% of total SHAP importance (**Fig. 4J**). These 211 positions are representative, not an exhaustive enumeration of all disease-associated variation.

**Figure 4.**
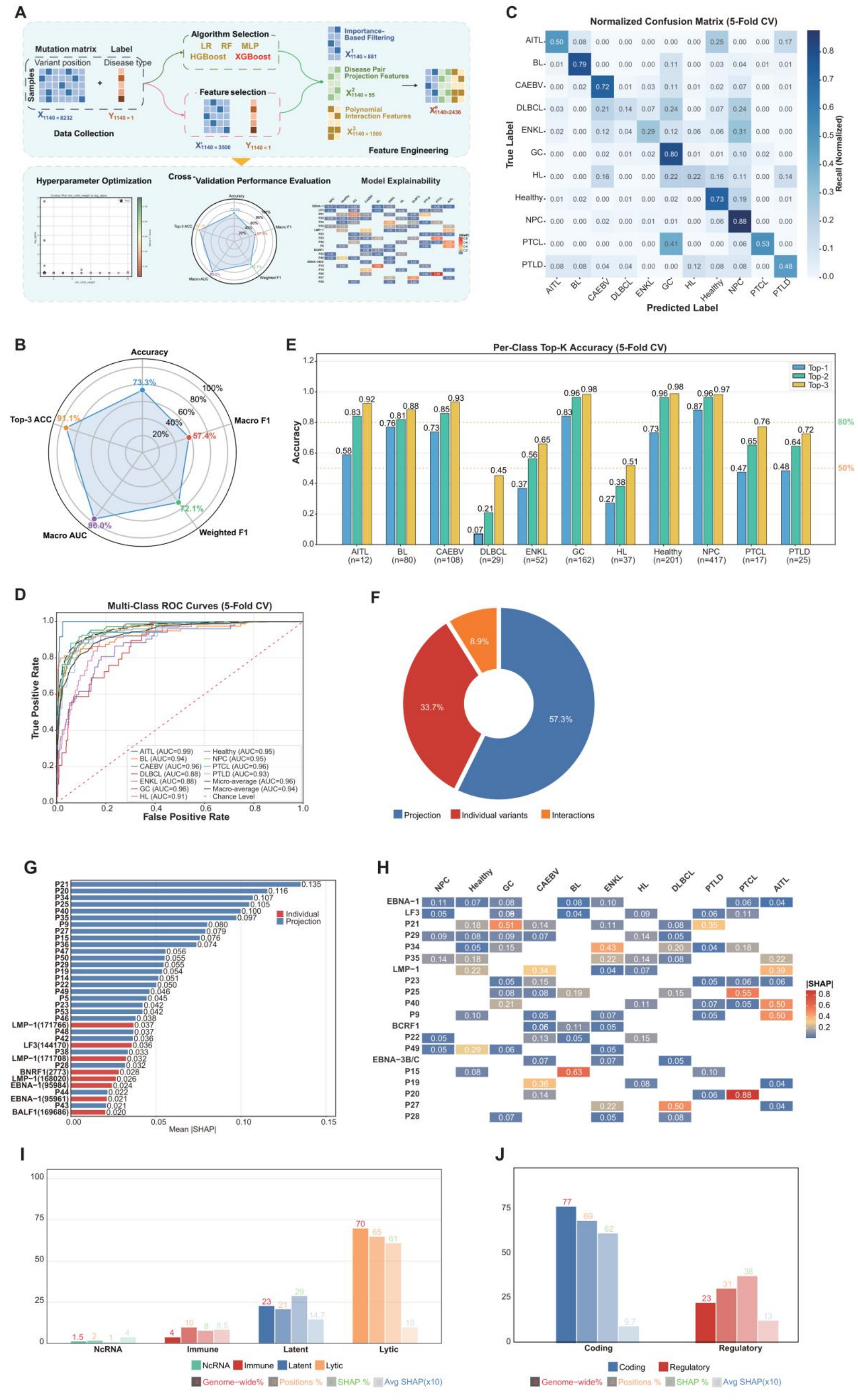
A classifier prioritizes 211 representative disease-discriminating positions. **A**, End-to-end ML pipeline: the 1140-sample × 8232-position mutation matrix was decomposed into individual (881), projection (55) and polynomial-interaction (1500) feature sets (total 2436), filtered by importance, and fed to five classifiers, the best XGBoost model was selected by Bayesian hyperparameter optimization, evaluated by 5-fold cross-validation and interpreted via SHAP. **B**, Classification metrics of the optimized XGBoost model (5-fold CV): overall accuracy (0.733), Top-3 accuracy (0.911), macro F1 (0.574), macro AUC (0.960), weighted F1 (0.721). **C**, Normalized confusion matrix, showing high discriminability for NPC and BL and overlap among B-cell and T/NK-cell lymphomas. **D**, Multi-class ROC curves (per-class AUC 0.88–0.99; ROC macro-average AUC 0.94). **E**, Per-class Top-k accuracy, showing the largest gains for HL and DLBCL. **F**, Decomposition of total SHAP importance by feature source, projection (57.3%), individual variants (33.7%), interaction (8.9%). **G**, Top disease-discriminating positions by mean |SHAP| (LMP-1 171766/171708/168020, EBNA-1 95961/95984, LF3 144170, BNRF1 2773). **H**, Per-disease SHAP heatmap of top positions. **I**, Functional-category enrichment (ncRNA/immune/latent/lytic) by genome-wide fraction, position fraction, SHAP fraction and average per-position SHAP. **J**, Coding versus regulatory comparison (genome-wide 77%/23%, positions 69%/31%, SHAP 62%/38%), showing enrichment of regulatory positions among disease-discriminating variants.

### Three functional axes of disease-discriminating variation

Functional annotation of the 211 positions across 51 genes organized them into three functional dimensions of disease-discriminating variation (**Fig. 5A**). Each disease exhibited a distinct three-axis recipe. NPC was the most balanced (30.4% immune, 33.4% latent, 36.2% lytic) and carried the highest immune-evasion contribution. GC was lytic-dominant (81.7% lytic). Healthy carriers showed the highest latent contribution (41.4%) (**Fig. 5A**). These percentages are model-attribution shares from absolute SHAP values. They reflect classifier reliance on each axis, not direct measurements of biological activity. Unsupervised clustering of the 211 positions reproduced this three-group structure, though this grouping largely reflects the gene-function categories used to define the axes (**Fig. 5B**). Absolute SHAP contributions showed no significant pairwise correlation across the 11 classes (**Fig. 5C**). This is descriptive only, given the limited number of classes (n=11), and cannot establish statistical independence. The immune-evasion axis (17 positions, 2 genes, dominated by BCRF1) comprises genes involved in immunosuppression^30^. The latency-signaling axis (51 positions, 8 genes, centered on LMP-1 and the EBNA family) comprises genes involved in latency and proliferative signaling^31^. The lytic-activity axis (142 positions, 40 genes) comprises genes involved in lytic reactivation and virion production^32^ (**Fig. 5D**). The lytic predominance reflects the large number of lytic positions, not greater per-position importance (**Fig. 5E**). Per-gene SHAP attribution showed that each axis is dominated by a small set of genes: BCRF1 (immune), EBNA-1 and LMP-1 (latent), and BPLF1, BALF2, LF3 and BHLF1 (lytic)^33^. Regulatory positions constituted 31% of the 211 positions yet contributed 38% of SHAP importance. Only 30% were missense, with high-impact variants essentially absent (one position, 0.5%) (**Fig. 5D, E**).

**Figure 5.**
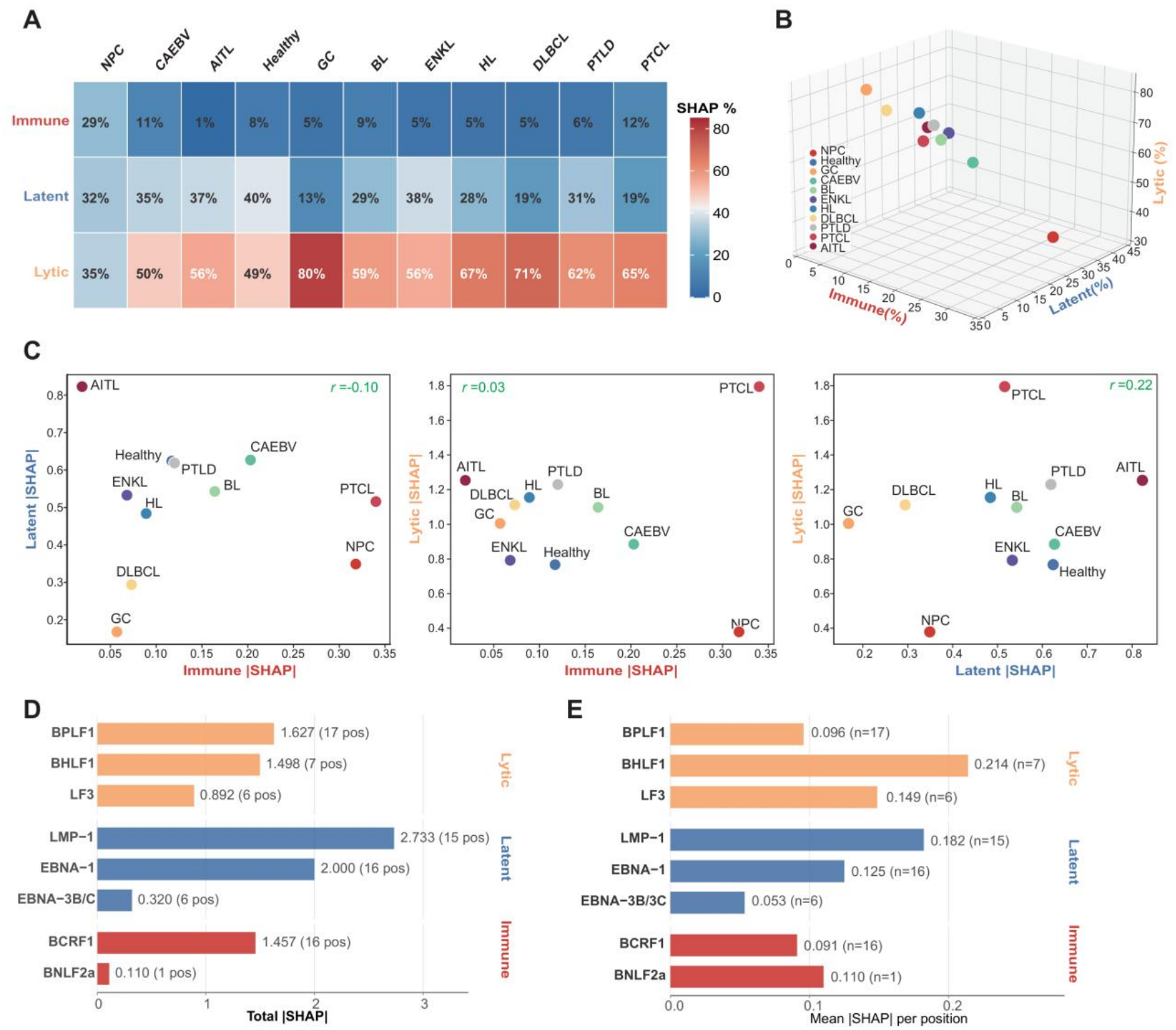
Three functional axes of disease-discriminating variation. **A**, Three-axis decomposition of the 211 SHAP-validated positions into per-disease percentage contributions across the three axes (immune evasion, latency signaling, lytic activity), color-coded for each axis respectively. **B**, Three-axis scatter placing each of the 11 diseases in immune–latent–lytic space, showing clear separation of NPC and Healthy from the lymphoma cluster. **C**, Axis independence: pairwise correlations of absolute SHAP contributions (Immune versus Latent, *r* = −0.10; Immune versus Lytic, *r* = 0.03; Latent versus Lytic, *r* = 0.22), which are descriptive only given the limited number of classes (n = 11). **D**, Per-gene total |SHAP| within each axis (immune: BCRF1, 1.457 across 16 positions; BNLF2a, 0.110 across 1 position; latent: LMP-1, 2.733 across 15 positions; EBNA-1, 2.000 across 16 positions; EBNA-3B/C, 0.320 across 6 positions; lytic: BPLF1, 1.627 across 17 positions; BHLF1, 1.498 across 7 positions; LF3, 0.892 across 6 positions). **E**, Mean |SHAP| per position per gene across the same eight genes and three axes, normalizing for gene length and showing the highest per-position contributions in BHLF1 (0.214), LMP-1 (0.182) and LF3 (0.149).

### Functional assays confirm that candidate variants alter gene function

We next tested whether the candidate variants alter gene function, using luciferase reporter assays in HEK293T cells and a virion-release assay in B95-8 cells. BCRF1 (immune evasion) shows pure promoter control. All 16 SHAP positions reside in the promoter and are partitioned by linkage disequilibrium into three modules. Module A co-segregates with NPC (76% carrier frequency), Module C is enriched in T-cell disease (PTCL, 49%), and Module B retains an NF-κB site in BL (70% wild-type). JASPAR analysis confirmed that three positions directly disrupt transcription-factor binding. Position 7689 (a 1-bp deletion) abolishes an EBNA-1 family-of-repeats site. Position 7427 (C→T) disrupts an E-box. Position 8243 (G→A) weakens an NF-κB half-site. Reporter assays confirmed reduced promoter activity of each module (**Fig. 6A–C**). LMP-1 (latency signaling) employs a mixed coding-regulatory strategy^34^. Its 15 positions are split between regulatory (47%) and coding (53%) regions. The strongest position (171708) alters Sp1/KLF enhancer spacing in the terminal repeat. Another (169046) stabilizes the 5′-UTR RNA structure (ΔMFE = −2.9 kcal/mol)^35^. A 14-bp in-frame deletion (168020) removes about five amino acids from the TM5/6 domain. Reporter assays confirmed these functional effects (**Fig. 6D–H**; **Extended Data Fig. 5–7**). BHLF1 (lytic activity) shows the most coding-biased profile (57% missense). The V18M substitution remodels the N-terminal interaction surface (volume +16%, hydrophobicity −55%) and reduces EBV DNA release relative to wild type. Its 5′-UTR position 40278 showed minimal structural effect (ΔMFE = +2.7 kcal/mol), consistent with expression restricted to the replicative cycle (**Fig. 6I–L**).

**Figure 6.**
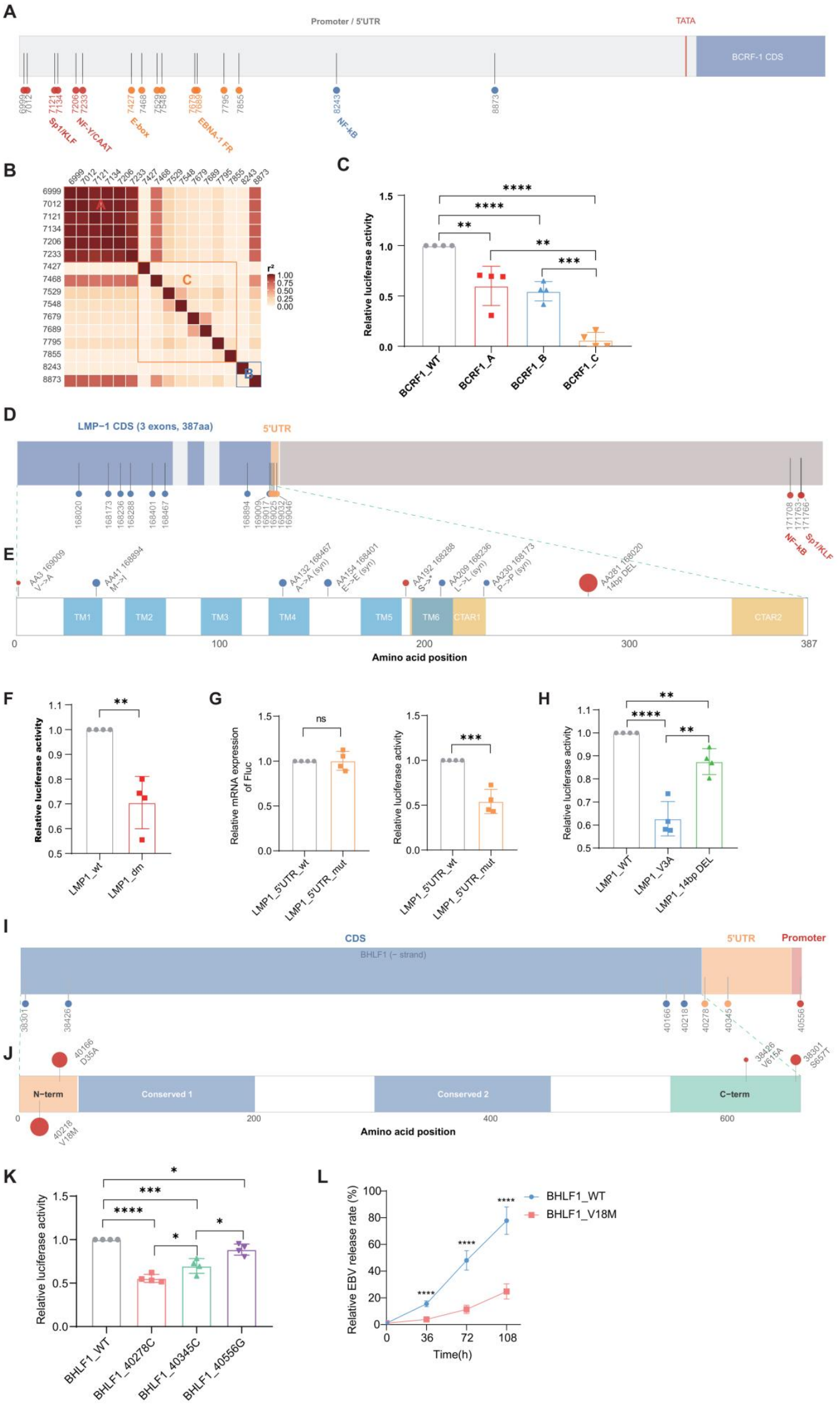
Functional assays confirm that candidate variants alter gene function. **A**, Promoter/5′UTR schematic of BCRF1 with the 16 SHAP positions and three LD-defined modules (A, 6999–7233; C, 7427–7855; B, 8243–8873), highlighting transcription-factor binding sites (Sp1/KLF, NF-Y/CAAT, E-box, EBNA-1 family-of-repeats and NF-κB half-site). **B**, Pairwise *r²* LD matrix of the 16 BCRF1 positions, with the C module outlined. **C**, Luciferase reporter assays confirming reduced promoter activity across BCRF1_A, BCRF1_B and BCRF1_C modules versus BCRF1_WT. **D**, Schematic of LMP-1 (three exons, 387 amino acids) with TR enhancer, 5′UTR and CDS, and SHAP values of its 15 positions across diseases. **E**, Amino-acid positions of LMP-1 changes along the TM1–CTAR1–CTAR2 architecture, including the 14-bp in-frame deletion at 168,020 (AA281) in TM5/6 and the V3A missense change. **F–H**, Functional validation by luciferase and mRNA reporter assays: (**F**) LMP1_dm(171708,171763,171766) shows reduced luciferase activity versus LMP1_wt; (**G**) LMP1_5′UTR_mut shows normal FLUC mRNA but reduced translation; (**H**) LMP-1 coding mutations (V3A and the 14-bp deletion) reduce NF-κB reporter activity, indicating impaired downstream signaling. **I**, Schematic of BHLF1 (negative strand) with promoter, 5′UTR and CDS, highlighting the seven SHAP positions. **J**, Amino-acid positions of BHLF1 changes along the N-term–Conserved 1–Conserved 2–C-term architecture, including V18M (40218) and D35A (40166) at the N-terminal interaction surface, and V615A (38426) and S657T (38301) at the C-terminus. **K**, Luciferase reporter assays of BHLF1_WT and three promoter mutants (BHLF1_40278C, BHLF1_40345C, BHLF1_40556G), showing reduced activity for all three mutants. **L**, Time-course of relative EBV release from B95-8 cells expressing BHLF1_V18M versus BHLF1_WT after TPA and sodium butyrate induction, showing markedly reduced lytic production for the V18M variant.

### Robustness of the disease-associated variant set

To assess the robustness of the 211-position set, we quantified the cumulative SHAP captured by selected features. The top-15 features per disease captured a median of 85.2% of cumulative SHAP importance (range 80.3–94.3%). Reaching 80% required a median of only 13 features. These features accounted for a median of 57.5% of per-disease SHAP, reflecting the polygenic nature of EBV’s disease signal. We selected features per disease because the most discriminative features differ across diseases; a global top-15 captured only 36% of total SHAP. The unselected long tail (ranks 16–60) remained enriched in the same three axes (92.9%; 100% in 8 of 11 diseases). It shared a median of 7 genes with the top-15 set (**Extended Data Fig. 9**). This distribution suggests that EBV disease association is polygenic and multi-site, not attributable to a small number of dominant loci.

## Discussion

This study provides a functional atlas of EBV genomic variants associated with disease diversity. The atlas rests on three converging lines of evidence: variation distributes by gene function, this variation distinguishes disease identity after controlling for geography, and representative prioritized variants alter gene function. Previous studies associated vIL-10 with immune evasion^36^, LMP-1 signaling with transformation, and lytic reactivation with pathogenesis^37^, but treated these as isolated phenomena. Our working model, which remains to be formally tested, presents them as three dimensions of a single combinatorial system. These axes represent more than a re-partitioning of known gene categories. Their weak SHAP correlations (*r* ≤ 0.22) and disease-specific recipes indicate separable, quantitative dimensions of disease variation. A classifier distinguishes disease identity from these variants at 6.4-fold above chance under held-out cross-validation. This shows that disease identity is informationally encoded in the viral genome. The model also explains two observations that challenged the latency-centric paradigm. CAEBV reflects lytic-axis overactivation^38,39^, a route independent of latency-program choice. Healthy carriers and Burkitt lymphoma reflect fine-tuning of the immune-evasion and lytic axes. BL carries a specific BCRF1 promoter module that may enhance immune evasion. Healthy carriers show the highest latent-axis contribution (41.4%) and the second-lowest lytic-axis contribution (50.8%), a pattern we interpret cautiously as a relatively quiescent program. Disease states therefore deviate from this program through the cumulative shift of three-axis settings. This distinction, attributable not to any single variant, has implications for how persistent viruses achieve phenotypic diversity without genomic restructuring.

Regulatory variation contributes disproportionately to this encoding. Regulatory positions are enriched among disease-discriminating variants (31% versus 23% genome-wide; OR=1.50). They contribute 38% of SHAP importance, higher than their 31% share. Each regulatory position therefore carries a larger average effect than each coding position. BCRF1 exemplifies this principle. All 16 disease-associated positions are regulatory, and its coding sequence is essentially invariant. As a vIL-10 mimic that must bind host immune receptors to suppress immune surveillance, its receptor-binding function cannot tolerate amino-acid change. Under host immune pressure, the virus therefore adjusts expression through promoter modulation, not protein alteration. More broadly, 67 of 84 protein-coding genes are under purifying selection. The extreme ω for EBNA-1 reflects its low-complexity Gly-Ala repeat, not positive selection. The correlation between gene function and regulatory reliance (immediate-early genes 48%, replication enzymes 9%) suggests a tendency that may extend to persistent pathogens. Genes whose fitness depends on expression timing evolve through regulatory variation, whereas genes whose fitness depends on amino-acid sequence evolve through coding changes. This partitioning of mutational strategy may represent a general evolutionary tendency for persistent viruses^40^. Regulatory variation also confers an advantage in reversibility. Promoter activity can be tuned in response to shifting host environments without altering protein sequence^41^. This may be advantageous for a virus navigating diverse tissues over a host’s lifetime. Similar tendencies may apply to other herpesviruses and persistent DNA viruses, in which immune-evasion genes evolve through regulatory tuning while structural proteins evolve through coding changes.

Lytic-cycle genes account for the largest share of disease-discriminating positions (142 of 211, 67%)^42^. This enrichment may appear paradoxical, because many EBV-associated diseases show latent infection with minimal lytic gene expression. The paradox resolves if these positions encode lytic potential, that is, the capacity to reactivate and produce virions, not the frequency of reactivation. Lytic genes can carry variants that remain silent during latency but shape outcome when reactivation occurs^43^. Several lytic-cycle genes have documented latency-associated functions, such as BHLF1 in B-cell immortalization^44^. Their variants may therefore influence pathogenesis in both lytic and latent contexts. Structural variation follows the same three-axis logic (**Extended Data Fig. 8**). Of 205 dual-evidence deletions across 67 samples, most concentrate in lytic-cycle genes, enriched in HL (24% versus 2%; OR≈16). Immune-evasion genes were not deleted in any of the 67 samples. This suggests axis-specific structural plasticity, though whether it holds for all genes requires further investigation. This modular architecture, with three functional axes rather than a single master switch, reflects the evolutionary constraints of EBV’s life cycle. The virus must persist in B cells (latency), reactivate to produce virions (lytic), and evade immunity^45^. These three processes are optimized through independently modulated axes. The combinatorial encoding of disease identity reflects deeper evolutionary constraints at three levels: functional, expression, and combinatorial. Functional constraint keeps interfaces finely co-evolved with host molecules. Expression flexibility lets invariant coding sequences adapt through regulatory tuning. Combinatorial encoding means that with m variable positions, the genotype space scales as 2^m^, providing ample capacity for diverse phenotypes without any single mutation bearing the full burden. This also explains why four decades of candidate-gene studies yielded associations but no unifying framework: the relevant signal is co-variation across positions, not individual loci.

Our work complements recent large-scale EBV genomic analyses^46^. These include cataloging variants across 990 genomes and validating EBNA3B as a tumor suppressor^47^. They also include mapping BART miRNA deletions in T/NK-cell disease, linking defective genomes to CAEBV, and characterizing host genetic determinants of EBV control^48^. Our distinct contribution is integrating population genomics, machine learning and functional characterization into a unified framework. Several limitations warrant acknowledgment. Sample bias (85% East Asian) limits global generalizability, and cross-cohort evaluation indicated limited generalization to cohorts unseen during training, suggesting that part of the reported cross-validation performance reflects within-cohort structure. Causality has not been formally established, and prospective cohorts will be required to determine whether disease-associated variants drive pathogenesis or are selected by the disease microenvironment. Functional characterization was restricted to one representative gene per axis, and structural variants were detected in only 67 (5.9%) of samples. For clinical translation^49^, the 211 positions provide a candidate-variant framework, not a standalone diagnostic panel, and prospective validation will be required before application^50^. Beyond EBV, the three-axis model offers a possible framework for persistent viruses^51^. Disease outcome may be encoded in the regulatory state of the viral genome. With advances in long-read and cell-free DNA sequencing, these measurable axis settings could become a class of viral regulatory biomarkers for predicting disease trajectory and guiding intervention.

## Methods

### Cohort assembly and quality control

EBV whole-genome sequencing data were retrieved from the DDBJ Sequence Read Archive (DRA) and NCBI Sequence Read Archive (SRA) in February 2026 using search terms (“Epstein-Barr virus” OR “Human herpesvirus 4”) AND “whole genome sequencing”. Reads were adapter-trimmed and quality-filtered using fastp v0.23.4 with default parameters, then aligned to the EBV reference genome (NC_007605.1) using BWA-MEM v0.7.17 with default parameters. PCR duplicates were marked using Picard MarkDuplicates v2.27.5. Variant calling was performed with bcftools mpileup (v1.17; −q 20 −Q 20 −a AD,DP) followed by bcftools call (v1.17; −mv −Ou). Variants were filtered with bcftools filter (QUAL ≥ 20, DP ≥ 10, allele frequency ≥ 5%). Samples were excluded in two sequential steps: 146 samples with mean sequencing depth below 100×, then 55 samples with genome coverage below 78%. From 1377 raw samples, 1176 samples passed QC after applying the coverage and depth thresholds. Infectious mononucleosis (IM; n = 8) and hemophagocytic lymphohistiocytosis (HLH; n = 4) were excluded as separate disease categories because of their small sample size, and the remaining samples were assigned to ten disease entities plus healthy carriers and an unclassified Other group (n = 24), giving 1164 samples for disease-comparison analyses. For machine learning, the heterogeneous Other group (n = 24) was further excluded, yielding 1140 samples (ten diseases plus healthy carriers). Geographic metadata were extracted from BioSample records and manually curated into nine regions (China, Japan, Africa, Europe, Unknown, SE Asia, Oceania, Americas, S. Korea).

### Variant annotation, mutation landscape and selection analysis

Throughout this study, “regulatory” variants denote variants annotated in non-coding regulatory regions (promoters, 5′/3′ UTRs and enhancer-like regions), i.e., non-coding regulatory-region variants, and the term does not by itself imply experimentally demonstrated regulatory function. Variants were annotated using SnpEff v5.2e with the NC_007605.1 reference database and classified by functional impact (HIGH, MODERATE, LOW, MODIFIER). Per-gene variant enrichment (**Fig. 1E**) was assessed by comparing observed variant counts per gene against genome-wide expectation and visualized as a volcano plot (log_2_ fold change versus −log_10_*P*). Positions present in at least three samples (n = 8232) were retained in a binary position-by-sample matrix; common variants for LD analysis were defined as positions with at least 59 mutated samples (approximately 5% frequency; n = 2656). Mutation hotspots were identified by sliding-window analysis (500-bp window, 100-bp step; Poisson model; fold change ≥ 2.0; FDR < 0.05; 1000 permutations), merging adjacent significant windows. Gene-level dN/dS ratios were estimated with the Nei-Gojobori method and Jukes-Cantor correction (seqinr v4.2-36). Hierarchical clustering of 87 EBV genes by mutation-impact spectrum used Ward’s method with Euclidean distance, and gene functional classes were annotated from the NCBI RefSeq EBV gene classification.

### Linkage disequilibrium, EBV typing and population structure

Pairwise LD (*r²*) among 2656 common positions was computed with PLINK v1.9 (–r2 – ld-window 99999 –ld-window-kb 100000). For EBV type 1/2 classification, PCA was performed on variant positions within the EBNA-2/LP (35–40 kb) and EBNA-3 (80–90 kb) regions using scikit-learn v1.5 (centering without scaling), followed by k-means (k = 2, nstart = 25) on joint PC1 scores; stability was assessed by 1000 bootstrap replicates (mean adjusted Rand index > 0.95). Unsupervised k-means clustering of the 1164 samples on 8232 positions used k = 25, determined by the elbow method and silhouette analysis, with cluster stability assessed by 1000 bootstrap replicates. The Euclidean distance matrix (1164 × 1164) was computed with scipy.spatial.distance.pdist; PERMANOVA used the adonis2 function (vegan v2.6-4999 permutations) with the formula distance ∼ geography + disease. Full-length consensus sequences were generated with bcftools consensus (v1.17), aligned with MAFFT v7.520, and maximum-likelihood phylogeny inferred with IQ-TREE v3.1.1 (ModelFinder; 1000 ultrafast bootstraps), midpoint-rooted and visualized with ggtree v3.14.0.

### Machine learning

An XGBoost multi-class classifier (xgboost v3.2.0) was trained on 1140 samples with class weights inversely proportional to class frequencies. Feature selection used mutual information (scikit-learn mutual_info_classif). Three feature types were constructed: 881 individual variant positions (binary), 55 disease-pair projection features, each defined as the projection of variant profiles onto the class-mean difference vector between a pair of disease classes, and 1,500 polynomial interaction features (pairwise products). Five classifiers (logistic regression, random forest, MLP, histogram gradient boosting, XGBoost) were compared under five-fold stratified cross-validation. To avoid information leakage, all feature engineering and feature selection (mutual-information selection, disease-pair projection and polynomial interaction features) were performed within each cross-validation fold using only the training partition, and the fitted transformations were then applied to the held-out fold. Model performance was evaluated by nested cross-validation: within each outer training fold, hyperparameters were selected by an inner three-fold cross-validation using Optuna v3.5 (100 trials) on the training partition only, so that the held-out fold was never used for hyperparameter selection. The final deployed model was trained with the hyperparameters reported above (learning_rate = 0.045, max_depth = 8, n_estimators = 174, subsample = 0.741). SHAP values were computed with TreeExplainer (shap v0.44) using interventional feature perturbation. For each of the 11 classes, the 15 features with highest mean absolute SHAP were selected, expanded to genomic positions (individual features to one position, interaction features to two component positions, projection features to their ten component positions weighted by the projection direction), and deduplicated, yielding 211 disease-discriminating positions. Top-k accuracy was computed as the proportion of samples whose true label ranked within the top-k predicted probabilities (k = 1,2,3,5). For the long-tail analysis, features ranked 16–60 per disease were mapped to their cognate genes and classified into the three functional axes, and the proportion of tri-axis genes was compared between the top-15 and long-tail feature sets.

### Structural variation detection

Large deletions were detected by two orthogonal approaches and intersected. For read-depth analysis, per-position depth used samtools depth (−Q 20), with repeat regions (IR1–IR4, terminal repeats, short repeat elements, each extended 500 bp) masked; a sliding window (500 bp, 100-bp step) computed the depth ratio, with windows below 0.6 flagged and merged. For split-read realignment, soft-clipped bases (at least 20 bp) were realigned to the EBV reference with BWA-MEM, with breakpoints supported by at least five reads retained. The intersection (reciprocal overlap ≥ 0.5) yielded 205 dual-evidence deletions across 67 samples, assigned to nine functional clusters and tested by one-sided Fisher’s exact test with Benjamini-Hochberg correction.

### Functional-axis assignment

The 211 positions were assigned to three axes by gene-function annotation (immune evasion: BCRF1, BNLF2a; latency signaling: LMP-1/2, EBNA family, EBER-1, RPMS1; lytic activity: BHLF1, BPLF1, BALF2, LF3 and other lytic genes) by two independent researchers, with discrepancies resolved by consensus. Functional-category enrichment of the 211 positions (ncRNA, immune, latent, lytic) was assessed by comparing each category’s genome-wide fraction, position fraction, SHAP fraction and average per-position SHAP. Per-disease axis recipes were computed as the sum of absolute SHAP values normalized to percentages; axis independence was assessed by Pearson correlation across 11 classes.

### Transcription factor binding site analysis

TFBS predictions used JASPAR 2024 PWMs (Biopython v1.83) with a scanning window of ±50 bp. Motif disruption was quantified as the percentage change in PWM score relative to wild-type sequence. EBNA-1 FR binding was assessed against the palindromic consensus TAGCATATGCTA using a relative profile score threshold of 80%.

### RNA structure prediction and protein analysis

Minimum free energy structures were predicted with ViennaRNA RNAfold v2.6.4 (default parameters, 37 °C). Protein physicochemical changes (volume, hydrophobicity) were assessed with BioPython v1.83 (ProtParam).

### Experimental validation

Luciferase reporter assays were performed in HEK293T cells using pGL3-basic constructs. For BCRF1, wild-type and mutant promoter fragments spanning the three LD-defined modules (6981–7233 bp) were cloned upstream of firefly luciferase to assess transcriptional activity. For LMP-1, wild-type and mutant TR enhancer fragments (171700–171780 bp) and the 5′UTR were similarly tested, and FLUC mRNA was measured by RT-qPCR to distinguish transcriptional from translational effects. For protein function, LMP-1 expression plasmids (wild-type or mutant, including V3A and the 14-bp deletion) were co-transfected with an NF-κB luciferase reporter. For BHLF1, wild-type and mutant promoter fragments (5′UTR positions 40278, 40345 and 40556) were cloned upstream of firefly luciferase. Firefly luciferase activity was normalized to co-transfected Renilla luciferase (pRL-TK). For virion release, B95-8 cells (an EBV-positive marmoset B-lymphoblastoid line) were transfected with wild-type or V18M BHLF1 expression plasmids, induced with 12-O-tetradecanoylphorbol-13-acetate (20 ng ml⁻¹) and sodium butyrate (3 mM) to trigger lytic reactivation, and released EBV DNA in the supernatant was quantified by qPCR targeting BALF5. All experiments were performed in triplicate and repeated at least three independent times.

### Statistical analysis

Analyses used R v4.5.3 and Python v3.12. Multiple testing was corrected by Benjamini-Hochberg unless stated; PERMANOVA used 999 permutations; machine-learning performance used macro F1 under five-fold stratified cross-validation (seed = 42); all statistical tests were two-sided unless specified. Visualisation used ggplot2 v4.0.2 (R) and matplotlib v3.8 (Python).

## Data availability

All EBV whole-genome sequencing data analyzed in this study were downloaded from the DDBJ Sequence Read Archive (DRA) and the NCBI Sequence Read Archive (SRA), accession numbers for all samples are provided in **Supplementary Table S1**. The processed variant matrix, the 211 disease-discriminating positions with functional-axis annotations, and per-disease three-axis recipes are deposited in the ***EBV Genome Atlas***, an interactive database platform available at https://ebvatlas.com, and described in a separate database paper. These data are also provided in **Supplementary Tables S5 and S6**.

## Code availability

The trained machine-learning model and analysis code are available at GitHub[].

## Author contributions

Jianxin Wang: Conceptualization, Investigation, Formal analysis, Visualization, Writing – original draft. Xinghuan Ding: Conceptualization, Formal analysis, Writing – original draft. Li Huang: Conceptualization, Formal analysis, Writing – original draft. Xiaorui Liu, Jiyin Wang, Minghang Yu: Investigation, Formal analysis. Chaoyang Xiong: Formal analysis. Jun Zhang: Supervision, Writing – review & editing. Xi Wang: Supervision, Writing – review & editing. All authors read and approved the final manuscript.

## Supplementary Information

Supplementary Tables S1–S6 accompany this manuscript: S1, sample metadata; S2, mutation hotspots; S3, gene-level impact proportions; S4, PERMANOVA results; S5, the disease-discriminating positions with axis assignment and per-position SHAP values; S6, per-disease three-axis recipes.

## Figure Legends

**Extended Data Fig. 1.**
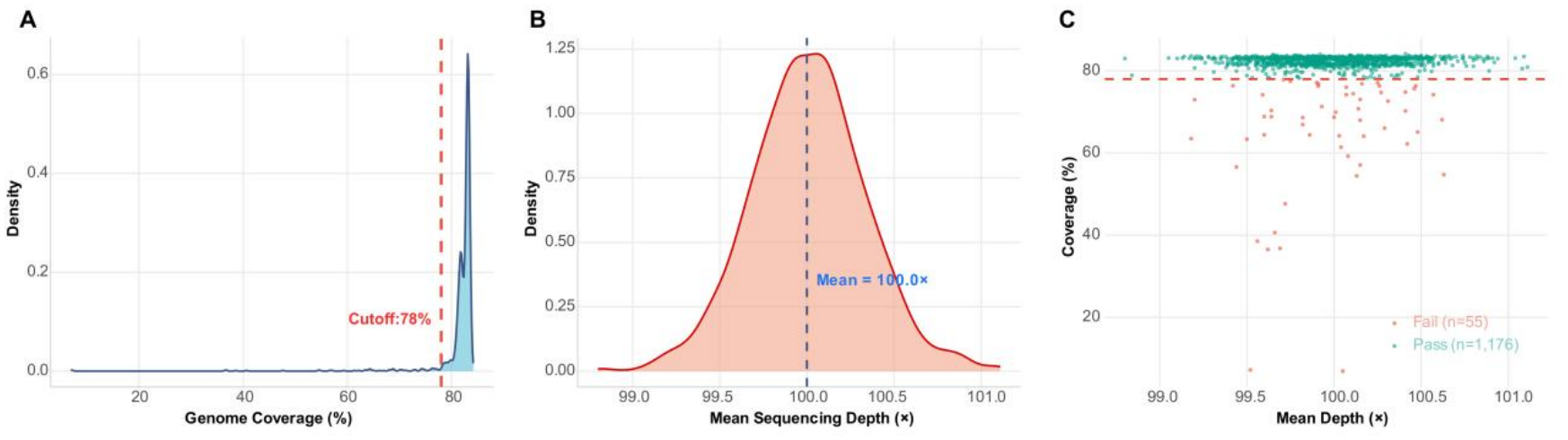
Quality control. **A**, Distribution of genome coverage (cutoff 78%). **B**, Distribution of mean sequencing depth (mean 100×). **C**, Coverage-versus-depth scatter showing passing (n = 1176) and coverage-failing (n = 55) samples, a further 146 samples were excluded for mean sequencing depth below 100×.

**Extended Data Fig. 2.**
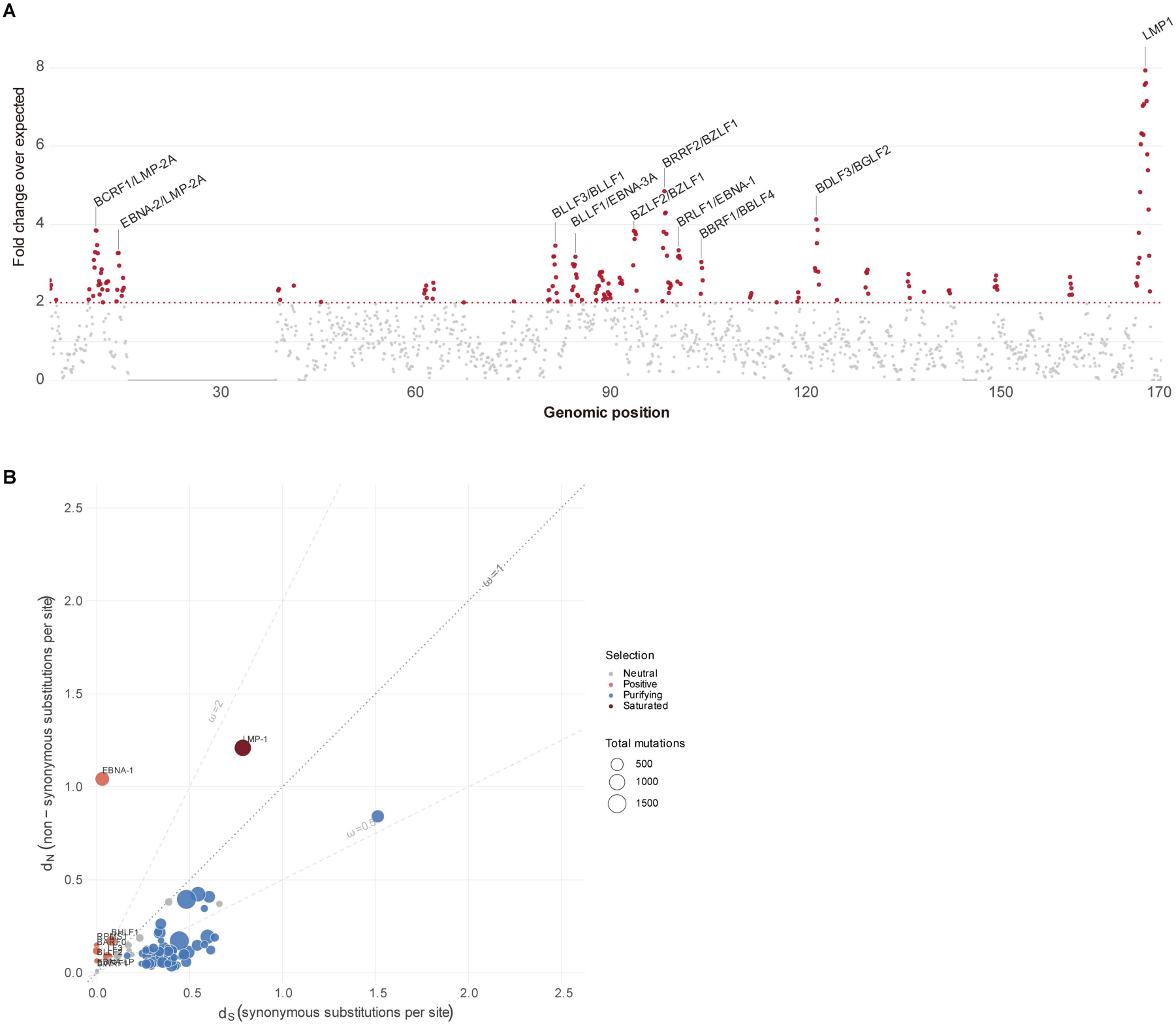
Mutation hotspots and genome-wide selection. **A**, Manhattan plot of fold change over expected mutation density across the EBV genome, highlighting the 29 significant hotspot regions (fold change ≥ 2.0, FDR < 0.05) with top hotspot genes (LMP-1, BRRF2/BZLF1, BDLF3/BGLF2, BCRF1/LMP-2A, BZLF2/BZLF1). **B**, dN/dS scatter plot across EBV protein-coding genes, showing 67 of 84 genes under purifying selection (ω < 1) and a few under positive selection (ω > 1), most prominently BHLF1 (ω = 2.2); the high ω for EBNA-1 (34.8) is a Gly-Ala-repeat artefact.

**Extended Data Fig. 3.**
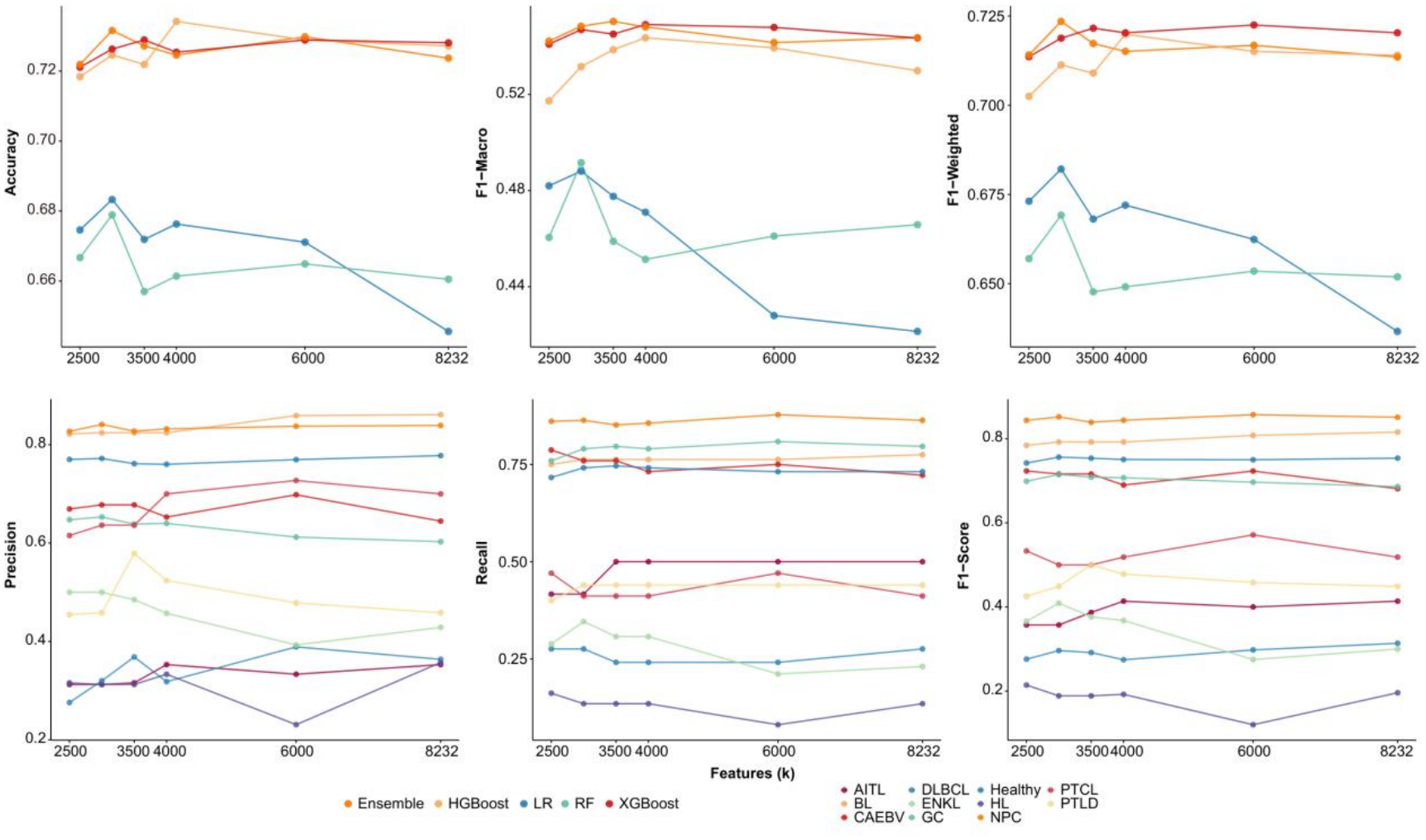
Classifier comparison across feature counts. Accuracy, macro-F1, weighted-F1, precision and recall of five classifiers as a function of retained features (k = 2500 to 8232), showing tree-based models (XGBoost, HGBoost) peak at k = 3500–4000.

**Extended Data Fig. 4.**
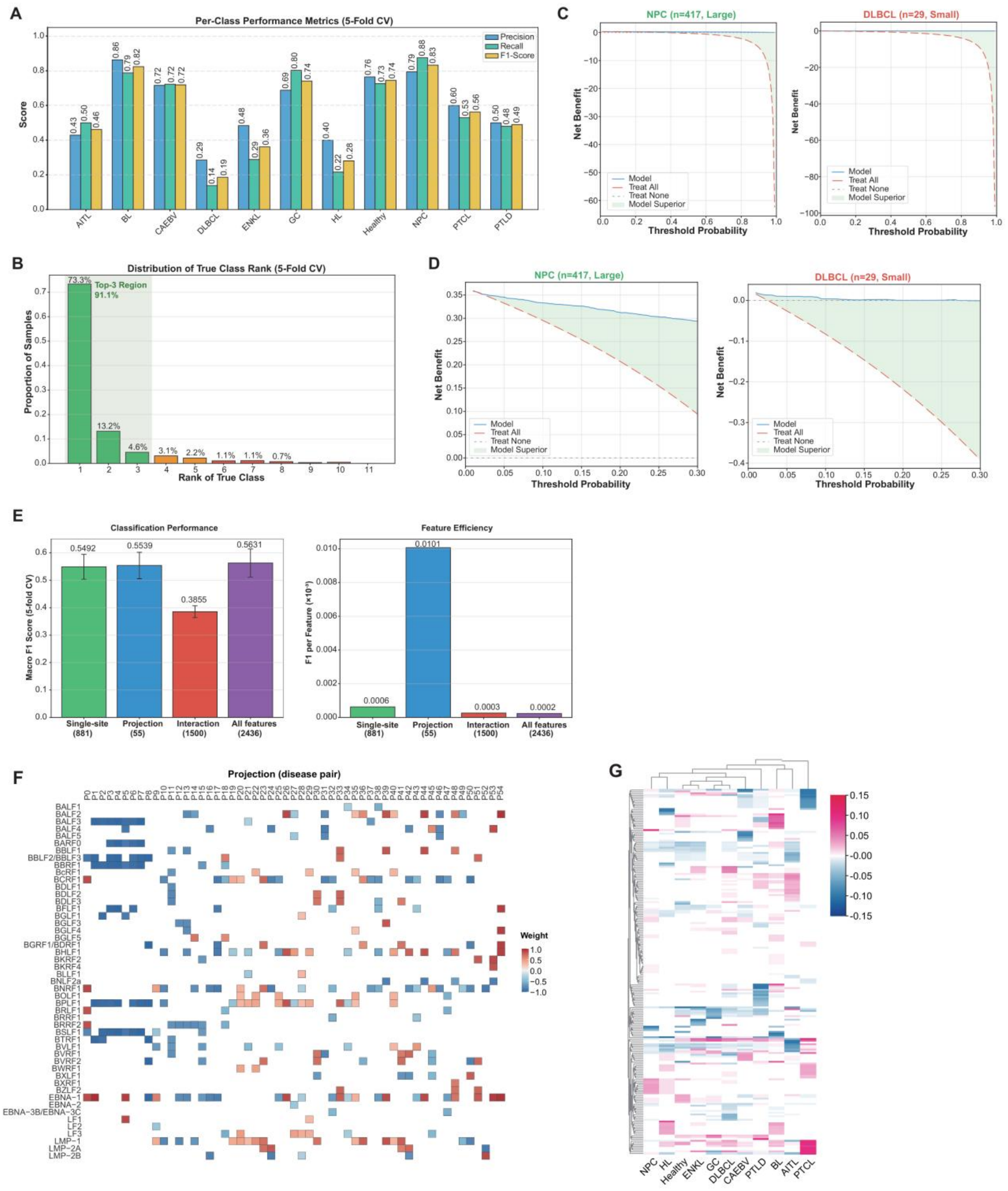
Machine-learning detail. **A**, Per-class precision, recall and F1-score. **B**, Distribution of true-class rank: Top-1 73.3%, Top-2 86.5%, Top-3 91.1%, Top-5 96.0%. **C**, Decision-curve analysis for NPC (n = 417, large class). **D**, Decision-curve analysis for DLBCL (n = 29, rare class). **E**, Classification performance and per-feature efficiency of each feature family (single-site 0.549, projection 0.554, interaction 0.386, all 0.563), obtained with default hyperparameters; the final model after hyperparameter optimization achieved a macro F1 of 0.574. **F**, Projection feature weights. **G**, Projection-weight heatmap across disease pairs and genes.

**Extended Data Fig. 5.**
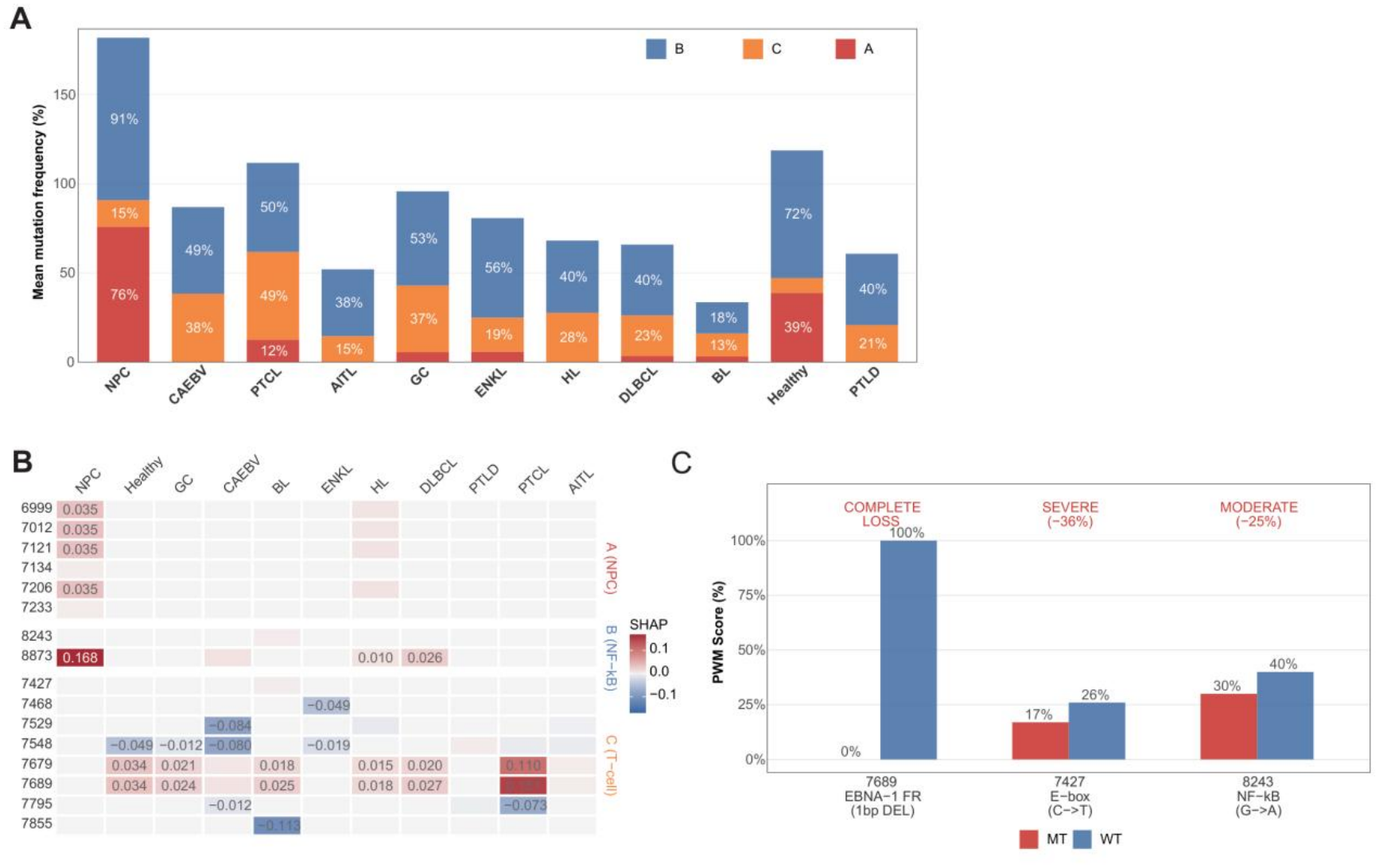
BCRF1 mechanism detail. **A**, Mean mutation frequency of each module across diseases (Module A co-segregates with NPC at 76%, Module C enriched in PTCL at 49%, Module B retained in BL at 70% wild-type). **B**, SHAP heatmap of BCRF1 positions by disease. **C**, PWM score changes for three key TF-binding-site mutations: position 7,689 (1-bp deletion) abolishes the EBNA-1 family-of-repeats site (Δ = −100%, COMPLETE LOSS), position 7,427 (C→T) disrupts an E-box (Δ = −36%, SEVERE LOSS), position 8,243 (G→A) weakens an NF-κB half-site (Δ = −25%, MODERATE LOSS).

**Extended Data Fig. 6.**
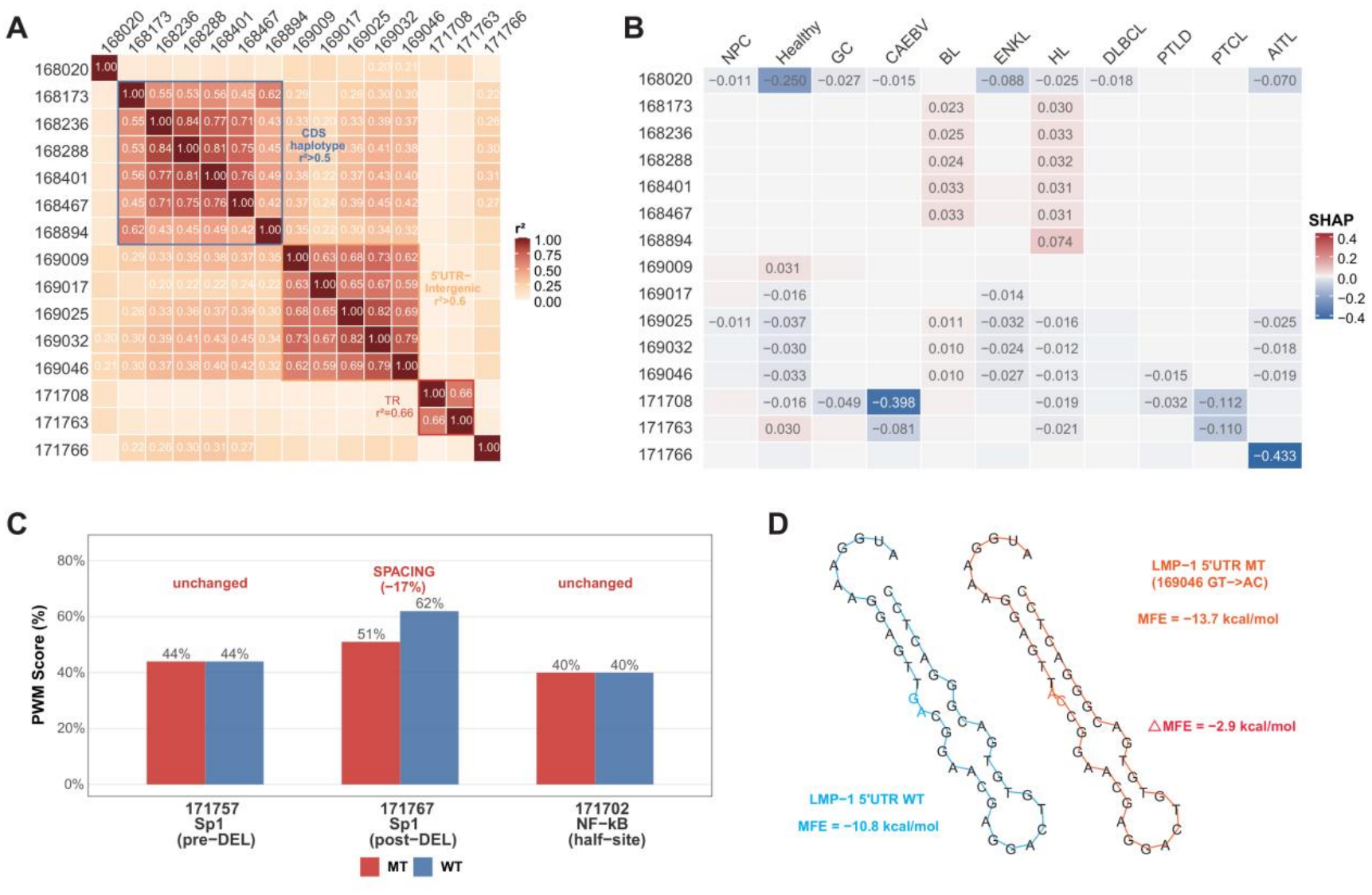
LMP-1 mechanism detail. **A**, Pairwise *r²* LD matrix of LMP-1 positions (CDS haplotype *r²* > 0.5; 5′UTR–intergenic *r²* > 0.6; TR *r²* = 0.66). **B**, SHAP heatmap of LMP-1 positions across 11 diseases, highlighting 171708 and 171766 as the strongest SHAP drivers. **C**, PWM analysis of three TF-binding sites: position 171757 Sp1 (pre-DEL) unchanged; position 171767 Sp1 (post-DEL) alters Sp1/KLF enhancer spacing (PWM Δ = −17%); position 171702 NF-κB half-site unchanged. **D**, RNA secondary structure of the 5′UTR (WT MFE = −10.8 kcal/mol versus 169046 GT→AC MT MFE = −13.7 kcal/mol; ΔMFE = −2.9 kcal/mol).

**Extended Data Fig. 7.**
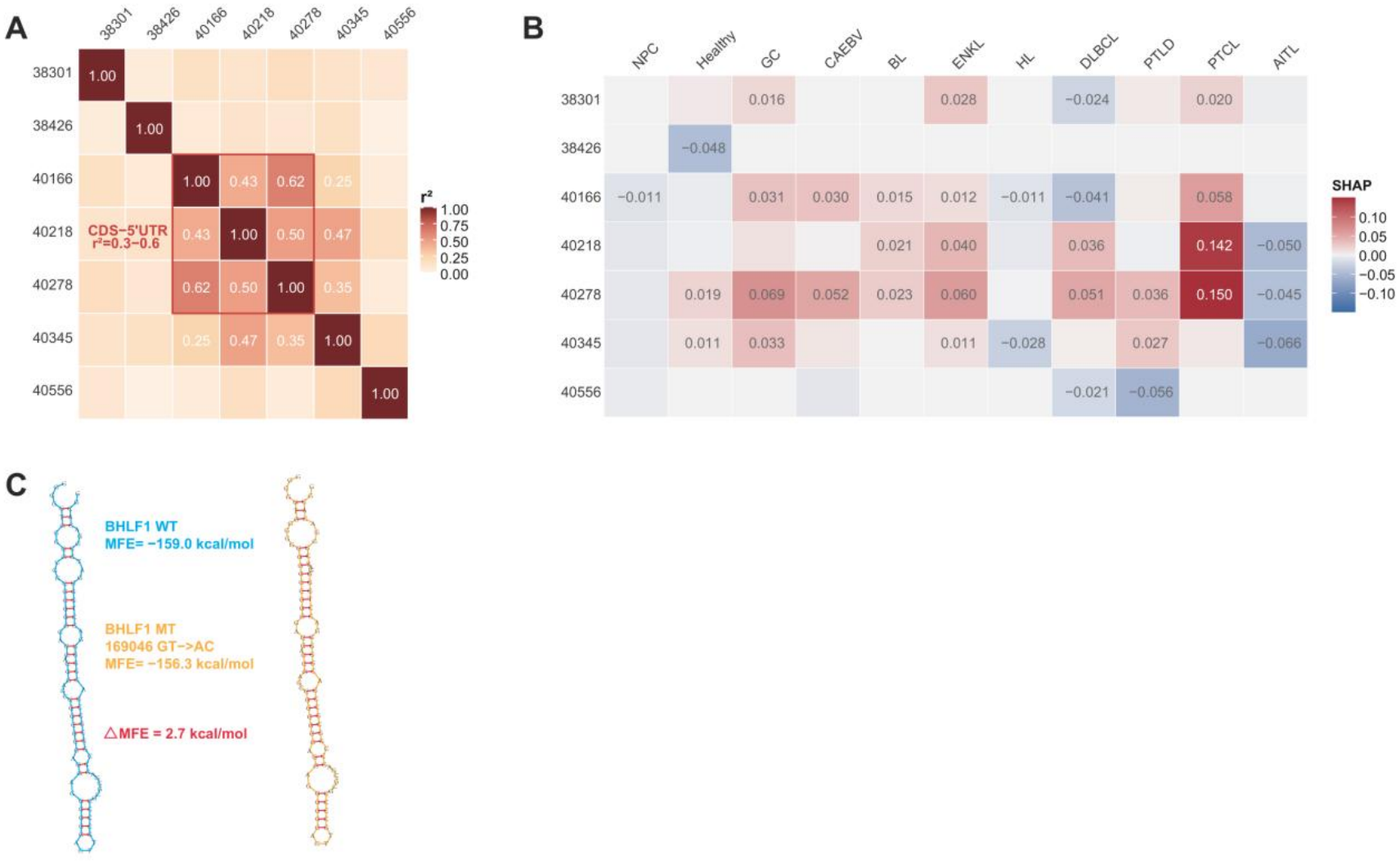
BHLF1 mechanism detail. **A**, Pairwise *r²* LD structure of BHLF1 positions (CDS–5′UTR junction *r²* = 0.3-0.6). **B**, SHAP heatmap of BHLF1 positions across diseases, with 40218 contributing the largest positive SHAP values in PTLD, GC, CAEBV and BL. C, RNA secondary structure of the 5′UTR (WT MFE = −159.0 kcal/mol versus MT MFE = −156.3 kcal/mol; ΔMFE = +2.7 kcal/mol).

**Extended Data Fig. 8.**
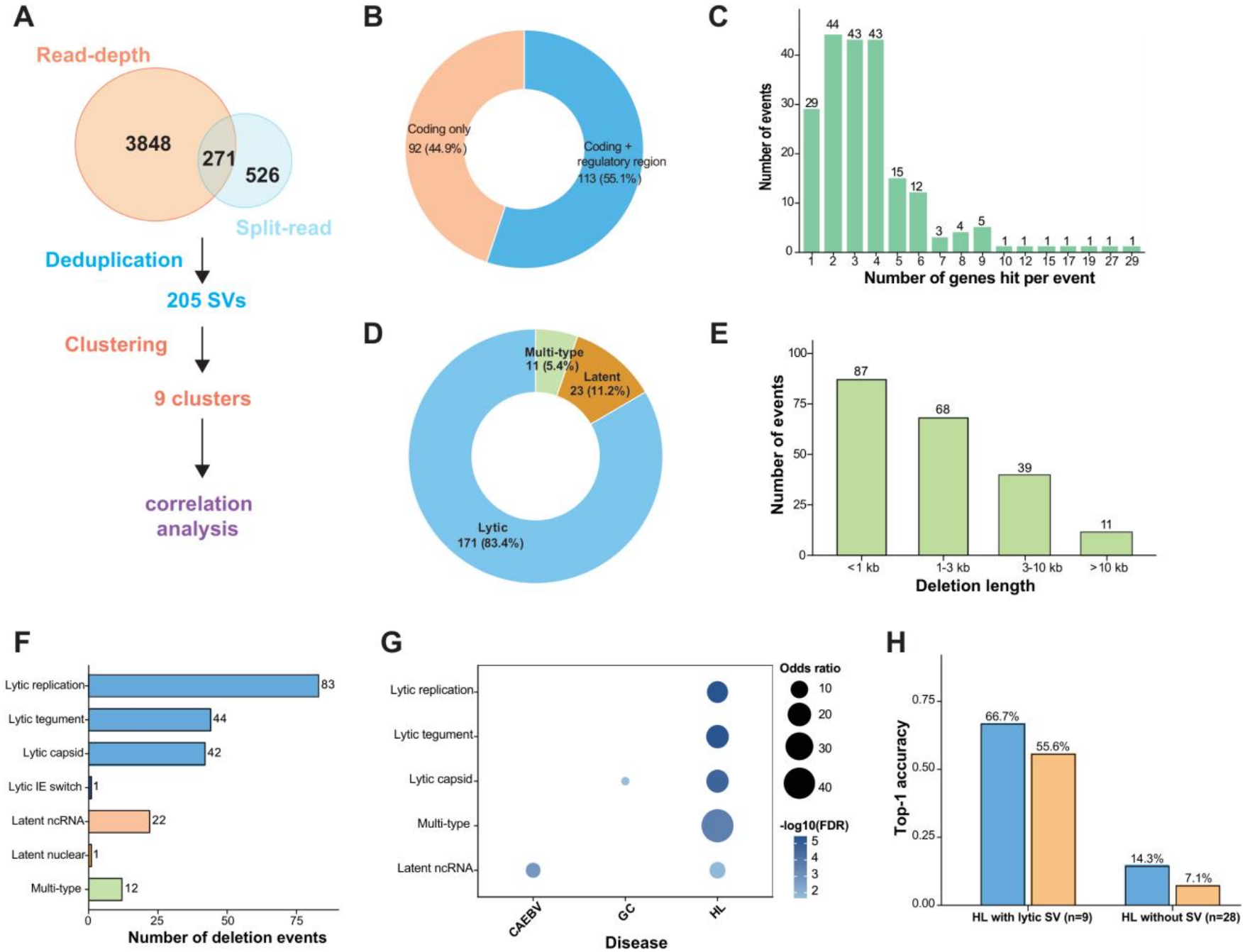
Structural variation analysis. **A**, Orthogonal detection: read-depth (271) and split-read (526) calls intersected to 205 dual-evidence deletions. **B**, Deletions affecting coding-only (92, 44.9%) versus coding-plus-regulatory (113, 55.1%) regions. **C**, Number of genes hit per deletion. **D**, Deletion length distribution (<1 kb to >10 kb). **E**, Functional cluster assignment, with lytic genes most frequently deleted (171, 83.4%). **F, G**, Disease enrichment of deletions (odds ratio and −log10 FDR), showing enrichment in CAEBV, GC and HL. **H**, Top-1 accuracy comparison for HL with versus without lytic structural variants.

**Extended Data Fig. 9.**
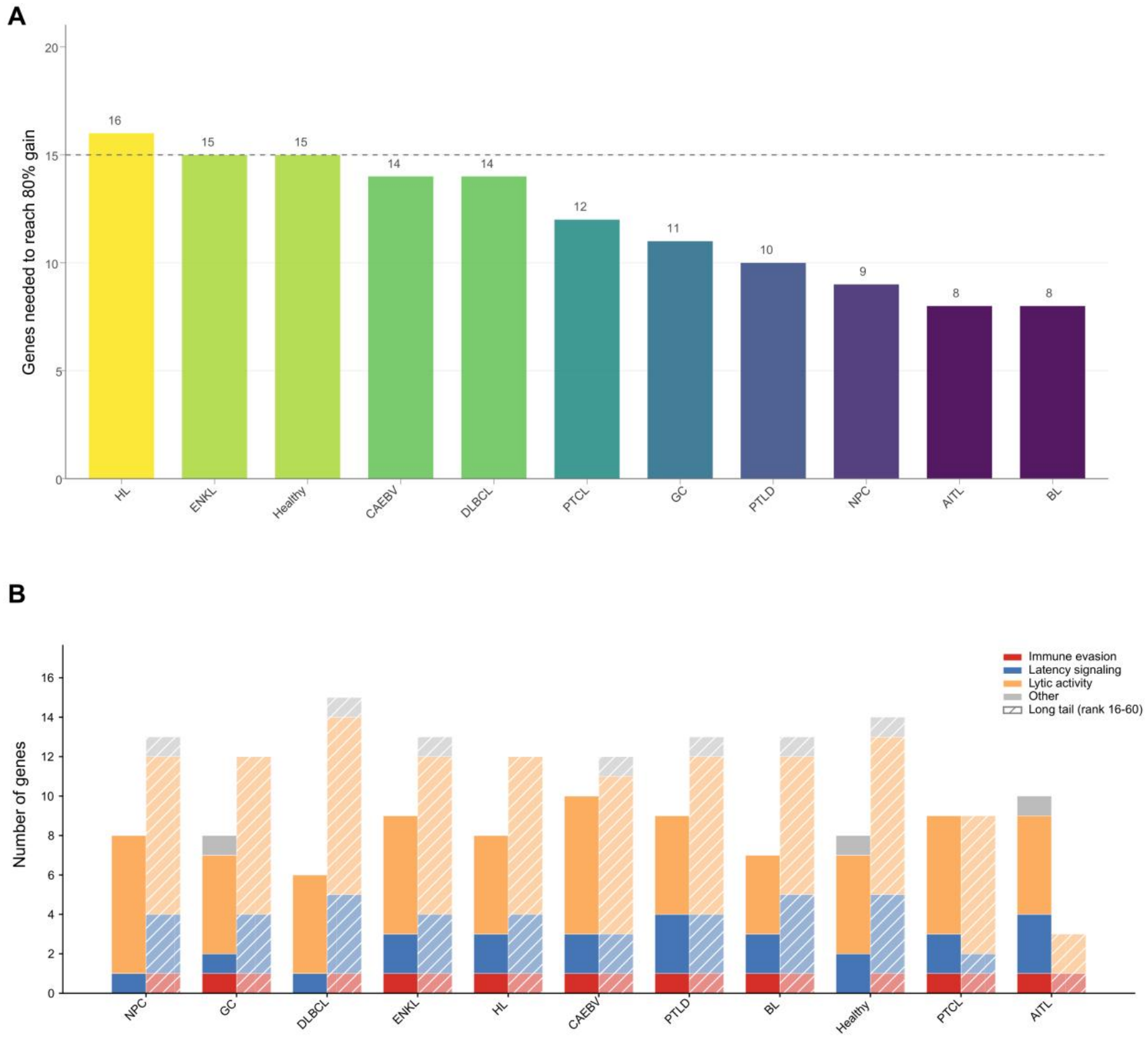
Cumulative SHAP and long-tail convergence. **A**, Cumulative SHAP contribution (as a percentage of the top-25 ranked features) as a function of the number of top-ranked features per disease, and the number of features required to reach 80% cumulative SHAP (k80; median 13, range 7–15). **B**, Proportion of tri-axis genes among the top-15 features (ranks 1–15) versus the long tail (ranks 16–60) for each disease, showing that the long tail remains strongly enriched in the same three axes (median 92.9%).

